# Self-association and complex formation of *M. tuberculosis* DprE1 and DprE2 in solution provide new insights for therapeutic intervention

**DOI:** 10.64898/2026.12.01.770698

**Authors:** Sonali Chhabra, Samir K. Nath, Raman Parkesh

## Abstract

Tuberculosis (TB), caused by *Mycobacterium tuberculosis* (Mtb), remains a major global health challenge and underscores the need for new therapeutic targets and strategies. The decaprenylphosphoryl-β-D-arabinose (DPA) biosynthetic pathway is essential for mycobacterial cell-wall assembly, with DprE1 (Rv3790) and DprE2 (Rv3791) catalyzing the final two steps of DPA synthesis. Although DprE1 has been extensively characterized structurally, limited structural information is available for DprE2 and for the organization of the DprE1-DprE2 enzyme pair. Here, we established conditions for the independent purification of both enzymes, enabling their individual biochemical and biophysical characterization and subsequent investigation of their interaction. We employed complementary approaches, including size-exclusion chromatography, circular dichroism spectroscopy, bio-layer interferometry, sedimentation velocity analytical ultracentrifugation, and small-angle X-ray scattering (SAXS), followed by SAXS-guided structural modelling to investigate their oligomeric organization. Both enzymes exhibited a propensity for higher-order association in solution, although molecular-mass estimates varied across the analytical approaches. Bio-layer interferometry demonstrated a direct interaction between DprE1 and DprE2, while AUC analysis of the mixed proteins identified a predominant species with an estimated molecular mass of approximately 160 kDa. Truncation analysis implicated the N-terminal region of DprE2 in its association with DprE1. Together, these findings provide a solution-state biophysical characterization of the individual enzymes and their interaction, offering insights into their organization during DPA biosynthesis.

## Introduction

Tuberculosis (TB), instigated by *Mycobacterium tuberculosis* (Mtb), continues to pose a significant global health threat, with around 1.1 million fatalities recorded in 2025 and an estimated quarter of the world’s population carrying latent Mtb infection (1). The extended application of first- and second-line antitubercular treatments has facilitated the emergence and dissemination of drug-resistant variants, such as multidrug-resistant (MDR) and extensively drug-resistant (XDR) tuberculosis (2–3). The escalating challenge of drug resistance, coupled with HIV-related tuberculosis, underscores the ongoing necessity for the discovery and confirmation of new therapeutic targets and the creation of antibacterial agents with innovative mechanisms of action (4).

The unique lipid- and carbohydrate-dense cell wall of Mtb is a crucial factor in bacterial endurance and serves as a promising target for the development of antitubercular medications. The cell wall of mycobacteria consists of various critical structural elements, such as peptidoglycan, arabinogalactan, and mycolic acids (5–8). DPA is a membrane-bound precursor crucial for arabinogalactan and lipoarabinomannan synthesis (9). The concluding two phases of DPA biosynthesis are enzymatically facilitated in succession by DprE1 (Rv3790) and DprE2 (Rv3791). DprE1 is an oxidoreductase reliant on FAD that catalyzes the oxidation of the 2’-OH group in decaprenylphosphoryl-β-D-ribose (DPR) to produce the keto-intermediate decaprenylphosphoryl-β-D-2′-keto-erythro-pentafuranose (DPX). DprE2 subsequently converts DPX into DPA, thus finalizing the epimerization of the ribose component to the arabinose configuration (10). DprE2 employs reduced nicotinamide adenine dinucleotide (NADH or NADPH) as a reductive cofactor. Genetic research has shown that the impairment of either DprE1 or DprE2 is fatal to Mtb, underscoring the critical nature of this pathway and the viability of both enzymes as therapeutic targets (11–14).

The DprE1-DprE2 pathway has been the subject of extensive target validation and inhibitor identification efforts. DprE1 has emerged as a prime target for antitubercular agents and more than 15 classes of inhibitors have been reported so far including covalent and noncovalent inhibition (15–16). Covalent inhibitors, like benzothiazinones, selectively target the catalytic Cys387 residue of DprE1, whereas non-covalent inhibitors bind to different sites of the enzyme by different binding mechanisms (17–19). DprE2 has recently been identified as the target of the nitroimidazole antitubercular drugs pretomanid and delamanid by Abrahams et al. (20) using whole-cell target engagement studies and DprE1-linked biochemical assays. These discoveries underscore the therapeutic potential of the DprE1-DprE2 pathway and emphasise the significance of comprehending the structural and functional properties of DprE2.

Biochemical characterization of *M. tuberculosis* DprE2 has been complicated by difficulties associated with obtaining stable, soluble protein preparations. Previous studies have therefore relied on co-purification of DprE2 with DprE1 to obtain the complex for biochemical characterization (21). The availability of independently purified DprE2 would enable its solution-state properties to be examined separately and provide a basis for investigating its interaction with DprE1. A recent cryo-EM study by Gao et al. resolved the architecture of the *M. tuberculosis* DprE1–DprE2 complex as a heterotetramer comprising a central DprE2 dimer flanked by two DprE1 subunits (22). However, the solution-state self-association properties of the individual enzymes and the determinants governing their interaction remain incompletely characterized. Given that DprE1 and DprE2 catalyze consecutive reactions in DPA biosynthesis, it also remains unclear whether their physical association provides a spatial framework for transfer of the DprE1-generated intermediate DPX towards the DprE2 active site. Importantly, to our knowledge, this study reports the first successful purification of *M. tuberculosis* DprE2 as an individual protein, independently of DprE1. This enabled us to characterize the biochemical and biophysical properties of both enzymes individually and subsequently investigate their interaction. We employed complementary approaches, including size-exclusion chromatography, sedimentation velocity analytical ultracentrifugation, circular dichroism spectroscopy, bio-layer interferometry, and small-angle X-ray scattering (SAXS). We further used SAXS-guided structural modeling to investigate the oligomeric organization of the individual enzymes and examined the contribution of the DprE2 N-terminal region to its association with DprE1. Together, these studies provide a solution-state biophysical characterization of the individual enzymes and their interaction, providing a basis for further investigation of their organization during DPA biosynthesis.

## Results

### I. Expression, purification and oligomerization of DprE1 and DprE2

The production and purification of DprE2 proved challenging, and several expression strategies involving different solubilizing tags and host strains were evaluated. Co-expression with molecular chaperones together with growth at lower temperature improved DprE2 expression levels (Figure S1). During initial size-exclusion chromatography (SEC) performed at 4 °C, DprE2 consistently eluted near the void volume, indicating the presence of a soluble, higher-order species or aggregated population, although the protein retained enzymatic activity. To reduce self-association, a panel of additives was evaluated (23). Among the conditions tested, 0.05% sarkosyl provided the most favorable balance between protein recovery and reduction of self-association. DprE2 eluted as a major peak at approximately 14 mL with apparent molecular weight of 120 kDa (Figure S2). This indicates that under SEC conditions, DprE2 exists predominantly as higher-order assembly.

The oligomeric behavior of DprE1 was also examined by SEC. DprE1 has been structurally characterized extensively, with 27 reported crystal structures, of which 25 exhibit dimeric and two monomeric arrangements. Several crystal structures additionally display higher-order assemblies under crystallographic conditions. In SEC, DprE1 predominantly eluted as a high-molecular-weight species of approximately 500 kDa, accompanied by smaller populations corresponding to approximately 100 and 50 kDa, consistent with dimeric and monomeric species, respectively (Figure S2). These observations indicate that DprE1, like DprE2, can populate multiple oligomeric states in solution. Importantly, we established a purification strategy that enabled the recovery of *M. tuberculosis* DprE2 independently of DprE1. This provided an opportunity to characterize the solution-state behaviour of DprE2 in isolation, before examining its association with DprE1.

Because DprE1 has been characterized structurally in multiple ligand-bound and holo forms, we next examined whether these structures display substantial conformational variability. Superposition of the available DprE1 crystal structures followed by analysis of per-residue RMSD and Q_res_ values revealed a high degree of structural conservation across most of the protein. Most regions exhibited RMSD values below 1 Å and Q_res_ values above 0.8 (Figure S3), despite differences in crystallization conditions and ligand occupancy. Greater structural variation was observed in residues 30-50 and 155-170, whereas the unresolved regions spanning residues 267-298 and 316-331 showed the expected deviations associated with structural disorder or missing electron density. Overall, the available structural data suggest that the core architecture of DprE1 is relatively conserved, while selected regions exhibit greater conformational flexibility.

### II. CD spectroscopy indicates folded DprE1 and DprE2 and altered thermal behaviour upon complex formation

CD spectra were collected at 10 °C and analyzed using multiple secondary-structure prediction algorithms (Figure 1). Both proteins displayed spectra consistent with well-folded globular proteins. For DprE1, the calculated secondary-structure composition was approximately 25 ± 3.16% α-helix, 20 ± 3.37% β-sheet, and 55 ± 2.83% disordered/other structure, consistent with the observed CD spectrum. DprE2 displayed a predominantly α-helical secondary structure, consistent with its classification within the short-chain dehydrogenase/reductase (SDR) family (24).

**Figure 1.**
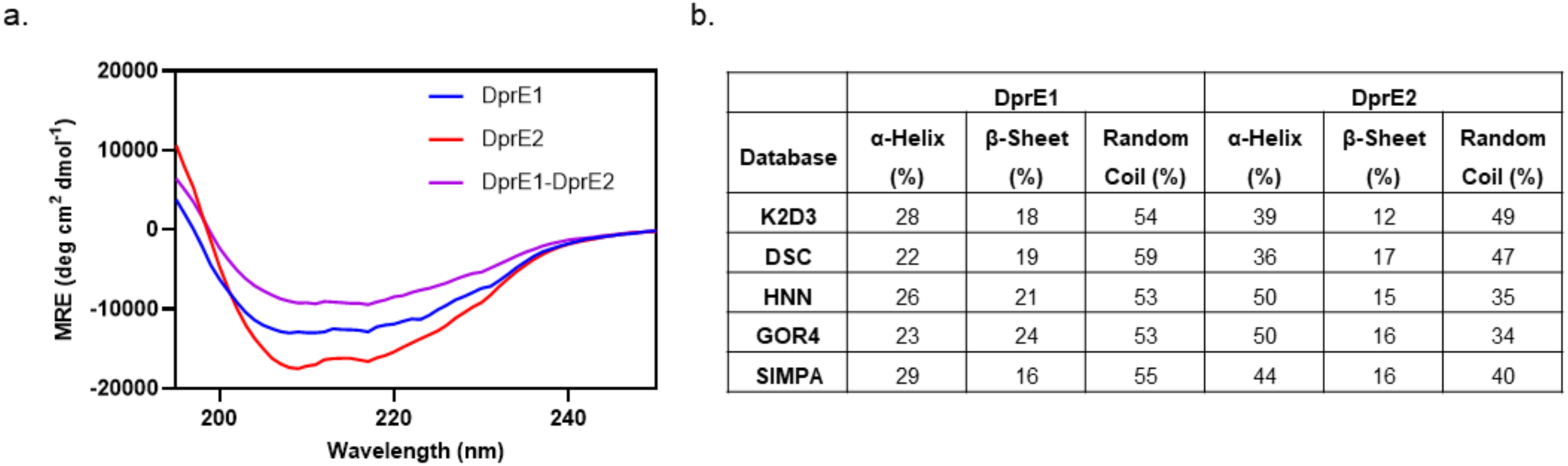
a. Far-UV CD spectra of DprE1, DprE2 and DprE1-DprE2 proteins showing their observed pattern of secondary structure, b. The secondary structure was calculated and subsequently compared to predicted structures from computational servers.

We then examined the structural integrity of the DprE1-DprE2 complex. DprE1 and DprE2 were mixed at a 1:1.3 molar ratio and examined by CD spectroscopy. The resulting spectrum was still consistent with a folded protein complex (Figure 1) and indicated that the association of the two proteins did not lead to gross structural destabilisation.

Thermal stability was then tested by melt curve analysis. The melting temperatures of DprE1 and DprE2 were 66.8 and 67 °C, respectively, whereas the DprE1-DprE2 complex exhibited a lower apparent melting temperature of ~60 °C (Figure S4). On cooling, the proteins exhibited little to partial refolding. CD spectroscopy indicates folded DprE1 and DprE2 and altered thermal behaviour upon complex formation, accompanied by a measurable change in thermal stability.

### III. DprE1 interacts directly with DprE2 in solution

Next we used bio-layer interferometry (BLI) to study the ability of DprE1 and DprE2 to form a complex. Biotinylated DprE1 (1 μM) was immobilised on streptavidin biosensors and subsequently exposed to increasing concentrations of DprE2 (0.4-6.4 μM). The resulting sensorgrams showed a concentration-dependent interaction of the two proteins (Figure 2). Binding analysis gave an apparent dissociation constant (*K*_D_) of 1.3 µM, indicating a direct interaction between DprE1 and DprE2 with micro-molar affinity.

**Figure 2.**
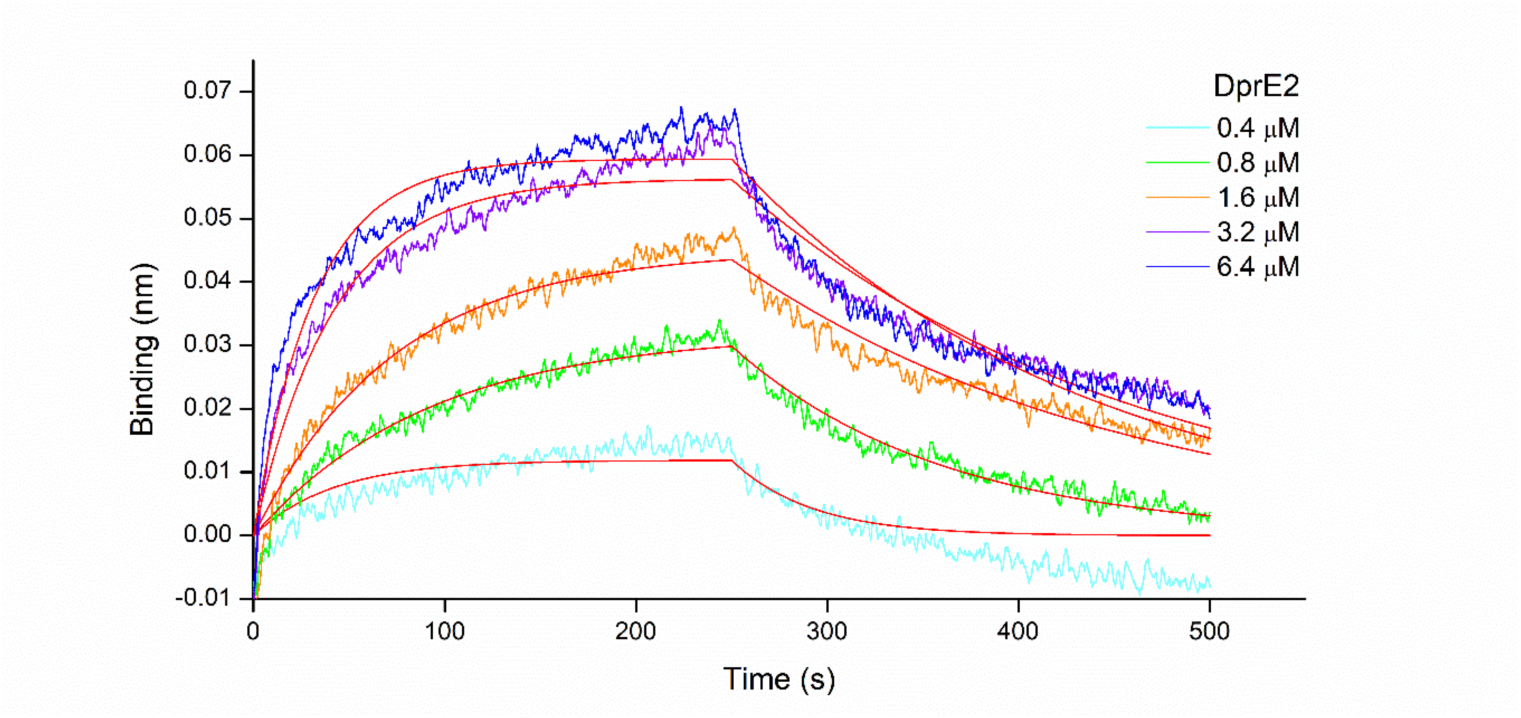
Bio-layer interferometry profile of DprE1 and DprE2 binding interactions, wherein biotinylated-DprE1 (1 µM) was immobilized on streptavidin biosensor tips and incubated over a range of concentration of DprE2 (0.4 to 6.4 µM). The binding sensorgrams, represented as nm shifts, are displayed in various colors corresponding to the DprE2 concentrations.

These measurements show that the association observed in the chromatographic experiments cannot be explained by nonspecific aggregation alone and that DprE1 and DprE2 can interact directly under the experimental conditions.

### IV. Analytical ultracentrifugation reveals higher-order assemblies

The oligomeric behavior suggested by SEC was further investigated using sedimentation velocity analytical ultracentrifugation (SV-AUC). Samples collected directly after SEC, without an additional concentration step, were used to minimize changes in oligomeric state associated with sample manipulation.

DprE1 displayed three major populations corresponding approximately to 50, 100, and 500 kDa, with a frictional ratio of 1.2 (Figure 3a,b). These populations are consistent with the monomeric/dimeric species and the higher-molecular-weight population observed by SEC. The presence of multiple sedimenting species further indicates that DprE1 can populate heterogeneous oligomeric states in solution.

**Figure 3.**
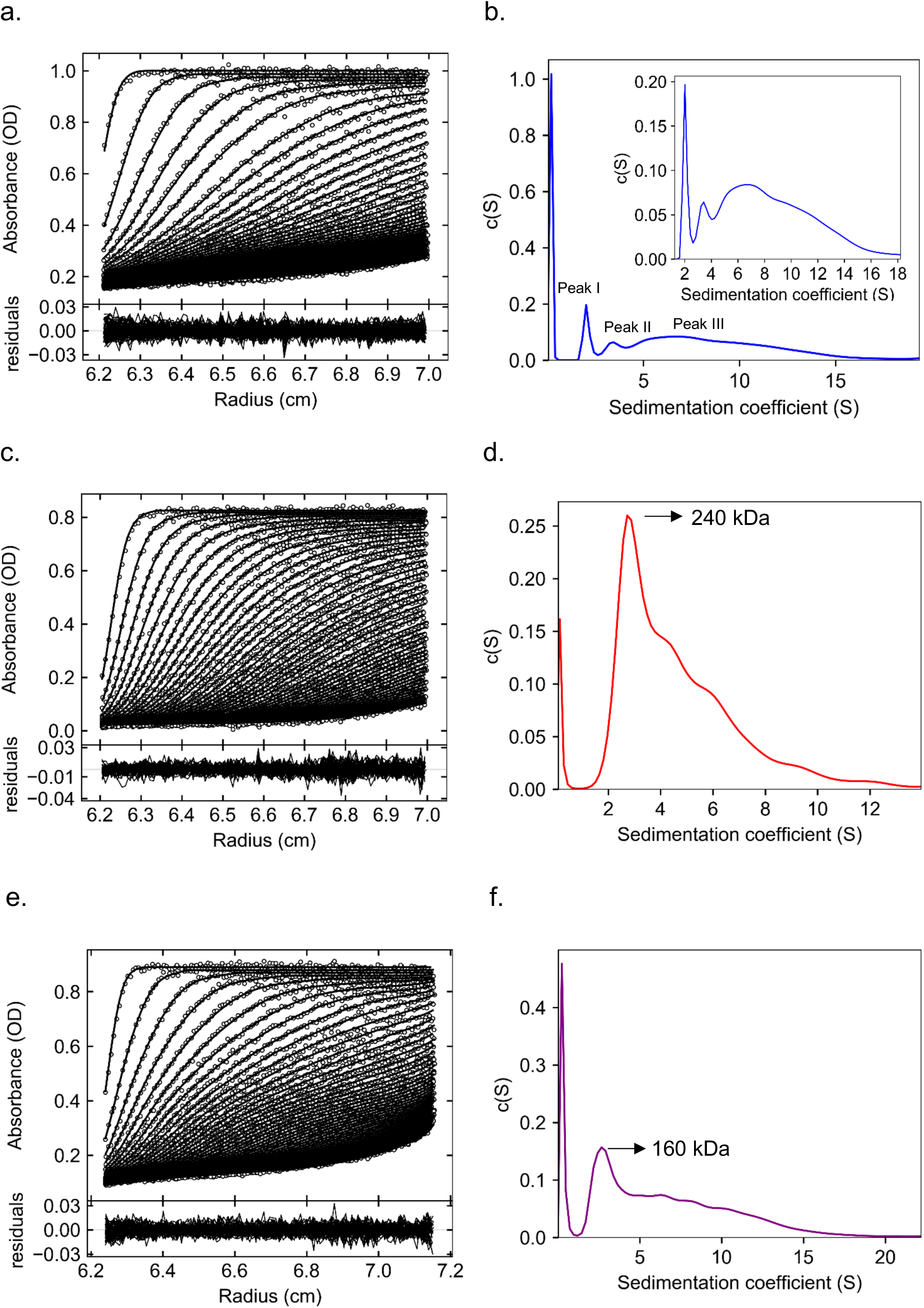
Resolving the oligomeric status of a-b. DprE1, the sedimentation velocity experiment shows three peaks, corresponding to 50 kDa, ~100 kDa, and ~500 kDa; c-d. DprE2, thesedimentation velocity experiment shows a major single peak corresponding to 240 kDa; and e-f. DprE1-DprE2 complex, the sedimentation velocity experiment shows a major single peak corresponding to 160 kDa.

In contrast, DprE2 displayed a predominant sedimentation peak with an observed sedimentation coefficient (S_w_) of 2.8 S and a frictional ratio of 1.3, corresponding to an estimated molecular mass of approximately 240 kDa (Figure 3c,d). The higher apparent molecular mass relative to the major SEC population suggests that DprE2 can form higher-order assemblies in solution. The difference between the SEC and AUC estimates may reflect sensitivity of the oligomeric state to concentration or solution/experimental conditions.

We next analyzed a DprE1-DprE2 mixture prepared at a 1:1.3 molar ratio. The complex exhibited a predominant sedimentation peak with an observed S_w_ of 2.5 S, equivalent to an estimated molecular mass of approximately 160 kDa (Figure 3e,f). The appearance of a distinct major species different from the individual protein populations is consistent with formation of a defined DprE1-DprE2 assembly under these conditions. Collectively, the AUC data support both self-association of the individual enzymes and formation of a higher-order DprE1-DprE2 species.

### V. SAXS provides structural information in solution for DprE1 and DprE2

To further characterise the solution state architecture of the individual proteins and their complex, small angle X-ray scattering (SAXS) measurements were performed for DprE1, DprE2 and DprE1-DprE2 complex (Figure 4). Scattering profiles did not show any evidence of significant aggregation or interparticle effects over the range of concentration studied. Normalised Kratky plots displayed bell-shaped profiles with maxima around sRg = 1.73, indicating predominantly globular conformations in solution.

**Figure 4.**
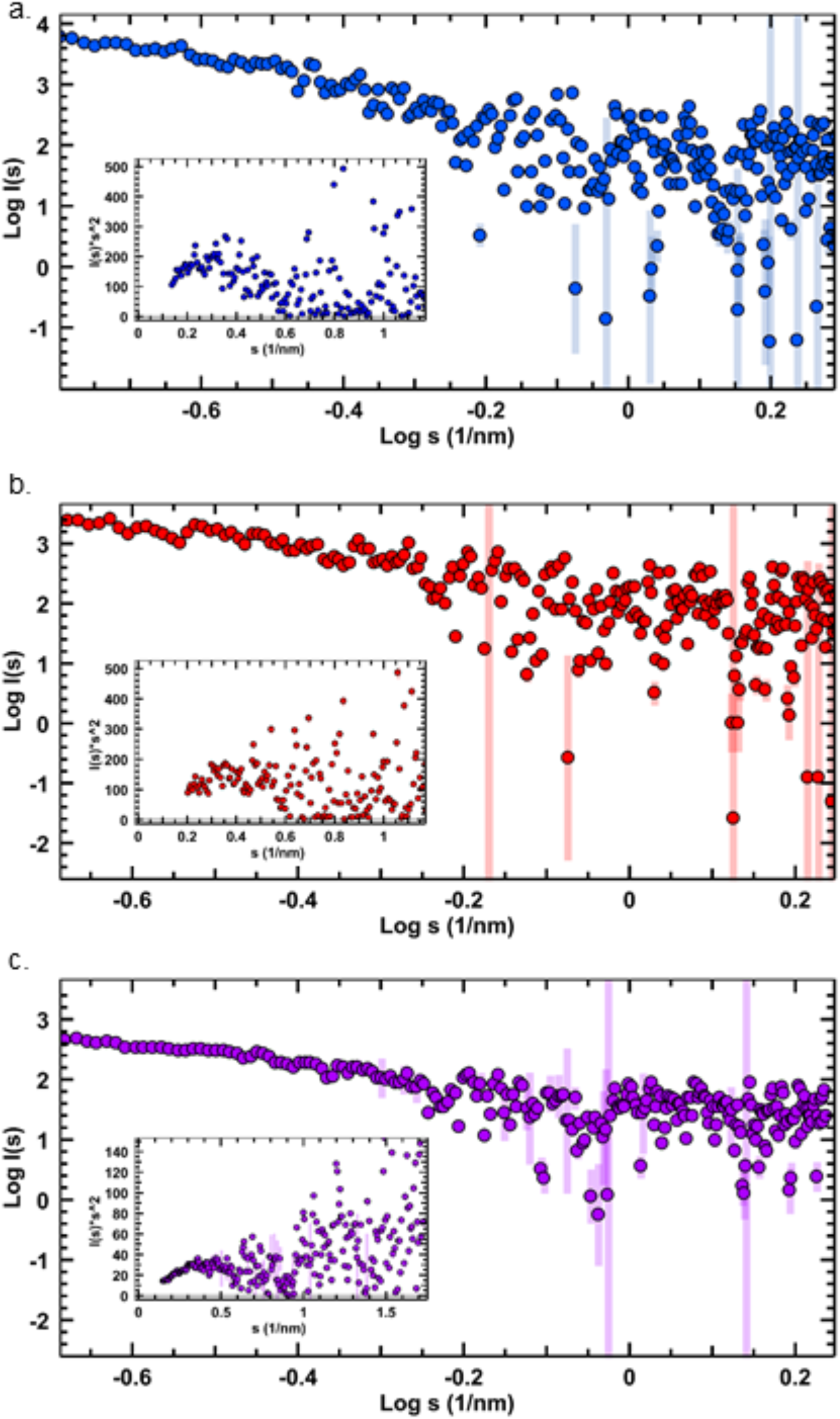
SAXS measurements for a) DprE1, b) DprE2, c) DprE1-DprE2. SAXS intensity I(s) data with the Kratky Plots in the inset.

Guinier analysis gave radius-of-gyration (Rg) values of 6.22 nm for DprE1, 6.33 nm for DprE2 and 5.22 nm for the DprE1-DprE2 complex. The molecular masses were calculated to be around 300 kDa for DprE1 and 240 kDa for DprE2 from the forward scattering intensity (I0). The mass values derived from SAXS are consistent with the presence of higher order oligomeric assemblies of both proteins and are consistent with the oligomerisation observed by SEC and SV-AUC.

The SAXS-derived molecular mass of DprE1 (~300-kDa) is compatible with an assembly of several DprE1 dimers, while the mass of ~240-kDa for DprE2 is compatible with a higher order oligomeric organization. Taken together, the SAXS data indicate that no enzyme is behaving primarily as a simple monomeric or dimeric species in the conditions studied.

### VI. SAXS-guided modelling supports candidate higher-order assemblies of DprE1 and DprE2

Structural models consistent with the experimental SAXS data were generated using AlphaFold2, GRAMM, and SASREF. Five top-ranked AlphaFold2 models of DprE2 were evaluated using RMSD and Qres analyses (Figures S5 and S6). As these monomeric models did not establish its oligomeric organization, protein–protein docking was performed using GRAMM, yielding two major dimeric clusters that differed primarily in the relative orientation of the subunits (Figure S7). These alternative dimer arrangements were subsequently used as starting models for SAXS-guided rigid-body modelling.

For DprE1, modelling based on the crystallographic dimer (PDB ID: 4P8L) supported a higher-order assembly with an estimated molecular mass of approximately 500 kDa (χ^2^ = 2.1; Figure S8a). For DprE2, modelling using the GRAMM-derived dimer configurations supported an oligomeric arrangement with an estimated molecular mass of approximately 240 kDa (Figures S8b and 8c).

SAXS-guided modelling of the DprE1–DprE2 complex evaluated 2:2 and 2:4 arrangements using both DprE2 docking clusters. The 2:2 models had estimated molecular masses of approximately 160 kDa and yielded χ^2^ values of 0.93 for both clusters. The 2:4 models had estimated molecular masses of approximately 220 kDa, with χ^2^ values of 0.97 and 0.91 for clusters 1 and 2, respectively (Figure S9). Although the χ^2^ values were comparable across the four models, comparison of the theoretical scattering profiles with the experimental SAXS data favoured the 2:2 arrangement, suggesting that it provides a better representation of the complex in solution.

Together, the SEC, sedimentation velocity AUC, and SAXS analyses indicate that both enzymes undergo self-association and form higher-order assemblies in solution. The detection of both proteins in the SEC fractions of the mixed sample, together with the predominant approximately 160-kDa species observed by AUC, supports the formation of a DprE1–DprE2 complex. The physical association of these sequential enzymes may contribute to their spatial organization during DPA biosynthesis, although whether it facilitates DPX transfer between their active sites remains to be established.

To further investigate the contribution of the DprE2 terminal regions to its interaction with DprE1, we examined the binding behaviour of N- and C-terminally truncated DprE2 variants. The N-terminally truncated variant showed no detectable binding to DprE1 in BLI experiments, whereas the C-terminally truncated variant retained binding behaviour comparable to that of WT DprE2. Notably, the N-terminally truncated protein exhibited a chromatographic profile comparable to that of WT DprE2 during size-exclusion chromatography, suggesting that the loss of detectable interaction was not accompanied by a major change in its apparent hydrodynamic behaviour. These findings indicate that the DprE2 N-terminal region contributes to its association with DprE1 (Figure S10).

## Discussion

The molecular mass estimates obtained using different biophysical approaches showed some variation, particularly for the individual proteins (Table S1), reflecting the distinct physical principles underlying these techniques. Size-exclusion chromatography estimates molecular mass based on hydrodynamic behaviour relative to calibration standards, whereas sedimentation velocity analytical ultracentrifugation (SV-AUC) provides information on the sedimentation behaviour of species in solution. SAXS-guided modelling, in turn, identifies structural arrangements compatible with the experimental scattering profile. For DprE1, the detection of multiple populations corresponding to approximately 50, 100 and 500 kDa by both SEC and SV-AUC suggests heterogeneous self-association in solution. For DprE2, the difference between the approximately 120-kDa apparent molecular mass estimated by SEC and the approximately 240-kDa estimate obtained by SV-AUC and supported by SAXS-guided modelling may reflect differences in hydrodynamic properties or the coexistence of distinct association states.

SEC of the incubated DprE1–DprE2 mixture resolved two distinct populations, with both proteins detected in each fraction by SDS-PAGE. The later-eluting population exhibited an apparent molecular mass of approximately 160 kDa, comparable to the predominant species identified by SV-AUC analysis of the unfractionated mixture. SAXS-guided modelling evaluated alternative 2:2 and 2:4 arrangements of the complex. Although the models yielded comparable χ^2^ values, comparison of their theoretical scattering profiles with the experimental data favoured the 2:2 arrangement, corresponding to an estimated model mass of approximately 160 kDa. This interpretation is consistent with the SV-AUC estimate and supports a heterotetrameric arrangement comprising two DprE1 and two DprE2 subunits as the most plausible model for the predominant complex. The earlier-eluting SEC population, which also contained both proteins, likely represents a higher-order complex-containing assembly, although its precise stoichiometry remains to be established.

Previous biochemical studies of *M. tuberculosis* DprE2 have largely relied on the co-purified DprE1–DprE2 complex, reflecting the challenges associated with obtaining suitable preparations of DprE2 independently (21). In the present study, we purified DprE2 separately and characterized its solution-state behaviour, enabling us to investigate its self-association independently of DprE1 and subsequently examine its interaction with DprE1. Furthermore, the self-association and interaction properties of both enzymes were characterized without chemical cross-linking. This provides a complementary solution-state biophysical perspective to the recent cryo-EM study by Gao et al. (22), in which detergent removal and chemical cross-linking were employed to facilitate structural determination of the DprE1–DprE2 complex. While the cryo-EM study provided structural information on the assembled complex, our work characterizes the individual enzymes, their self-association properties and their interaction in solution. All biophysical measurements were performed under consistent detergent-containing conditions, which should be considered when interpreting the observed oligomeric distributions.

The possible interaction between DprE1 and DprE2 has previously been explored through computational approaches, including molecular docking and molecular dynamics simulations, which proposed a potential interaction interface between the two enzymes (25). The involvement of the DprE2 N-terminal region in its interaction with DprE1 is consistent with earlier observations by Batt et al. (21), who reported reduced association following N-terminal truncation and proposed a possible role for this region based on their AlphaFold2 model. Our findings extend these observations through direct BLI-based assessment using independently purified DprE2. The C-terminally truncated variant retained interaction with DprE1, whereas the N-terminally truncated variant showed no detectable binding. Moreover, the latter displayed a chromatographic profile comparable to that of WT DprE2, suggesting that the loss of detectable binding was not accompanied by a major change in its apparent hydrodynamic behaviour. Together, these findings support a contribution of the DprE2 N-terminal region to its association with DprE1, although the precise molecular determinants of this interaction remain to be established.

Taken together, our findings demonstrate that DprE1 and DprE2 undergo self-association and associate with each other in solution, with the combined AUC and SAXS analyses favouring a 2:2 arrangement for the predominant complex. Given that these enzymes catalyse consecutive reactions in DPA biosynthesis, their association may have functional implications beyond simply bringing the two proteins together. It is conceivable that their interactions contribute to the spatial organization of the pathway, potentially facilitating intermediate transfer between the two active sites. Furthermore, the higher-order assemblies observed for the individual enzymes and the complex-containing populations raise the possibility that DprE1 and DprE2 may participate in larger supramolecular assemblies, providing an additional level of organization for DPA biosynthesis. Whether such assemblies influence enzyme activity, facilitate DPX transfer or contribute to substrate channeling remains to be investigated.

## Experimental Procedures

### Protein Expression and Purification

The genes Rv3790 and Rv3791 were cloned into the pET-16b vector between NdeI and BamHI sites. The proteins were co-expressed with Mtb and E. coli chaperones groEL (Rv0440) and groES, as described previously (26) with slight modifications. Briefly, the Mtb Rv0440 was cloned into the pGro7 (Takara, USA) vector by replacing the *E. coli* groEL with Mtb Rv0440 using In-Fusion Snap Assembly Kit (Takara, USA). The clones were co-transformed into *E. coli* BL21(DE3) strain cells. The cells were grown at 37 °C with 0.2 mg/ml l-arabinose until OD_600_ reached 0.4 to 0.6, followed by induction with IPTG (0.5 mM for DprE1 and 0.3 mM for DprE2) at 16 °C for 16h. The cultures were centrifuged (15 min, 8000 rpm), and the pellets were stored at −20 °C until further use. For purification, the pellet was resuspended in lysis buffer comprising 50 mM Tris pH 8.0, 200 mM NaCl, 10% glycerol, 1% sarkosyl (Sigma-Aldrich, USA), 5 mM imidazole, and 1 mM PMSF. The cells were lysed by sonication on ice (40% amplitude, 8s pulse on, 10s pulse off for 15 min), followed by centrifugation at 13000 rpm for 45 min. The lysate was then poured onto an immobilized metal affinity chromatography column, Ni-NTA (QIAGEN, Germany) for DprE1, Co-NTA (Thermo Fisher Scientific, USA) for DprE2, followed by stringent washing with wash buffer (50 mM Tris, pH 8.0, 200 mM NaCl, 10% glycerol, 0.1% sarkosyl, and 5 mM imidazole) and elution with increasing concentration of imidazole (20 mM to 500 mM) in the wash buffer. The eluted fractions were analyzed on 12% SDS-PAGE gel (Figure S2). N- and C-terminally truncated DprE2 constructs were generated in the pET16 expression vector using the In-Fusion Snap Assembly Master Mix (Takara Bio), following the manufacturer’s instructions. The resulting constructs were verified by DNA sequencing. The N-terminally (NΔ7) and C-terminally (CΔ24) truncated DprE2 constructs were expressed and purified using the same procedures as those described for the wild-type protein.

### Gel Filtration Chromatography

Approximately 10 mg of freshly purified protein was introduced into a Superdex 200 Increase 10/300 GL column, which had been equilibrated with a storage buffer consisting of 25 mM Tris at pH 8.0, 100 mM NaCl, 5% glycerol, and 0.05% sarkosyl, at a flow rate of 0.2 ml/min and a temperature of 4° C. The molecular mass of the proteins were estimated by comparison with standard proteins (Merck, MWGF200). Figure S2 displays information from gel filtration chromatography and standard graphs made from recognised reference proteins.

### Secondary Structure Analysis

Far-UV circular dichroism spectra of DprE1, DprE2, and the DprE1-DprE2 complex were acquired using a JASCO J-815 spectropolarimeter. Protein samples were adjusted to 0.06 mg/ml and measured at 10 °C in a 1-mm path-length cuvette. Spectral acquisition covered 190– 250 nm using a scan rate of 20 nm/min, a bandwidth of 1 nm, and a data interval of 0.1 nm. Ten successive scans were averaged for each sample. Corresponding buffer spectra collected under the same conditions were averaged separately and subtracted from the protein measurements prior to further analysis.

The obtained spectra reading (θ_obs_) were adjusted to Mean Residue Ellipticity (θ_MRE_) with the following equation:

θ_MRE_ = (100*θ_obs_)*/*[d* C* (n-1)]

The measured ellipticity was converted to mean residue ellipticity (MRE) using the equation shown above, where C represents protein concentration, d is the optical path length, and n is the number of amino-acid residues. MRE values were subsequently plotted in GraphPad Prism 8.0. Experimental spectra were analysed using K2D3 (27) to estimate α-helical, β-sheet, and unordered structural content. Sequence-based secondary-structure predictions were additionally obtained using GOR4, SIMPA96, DSC, and HNN (28–31). Thermal unfolding was assessed by monitoring ellipticity at 218 nm as a function of temperature, and apparent melting temperatures were estimated by regression analysis.

### Bio-Layer Interferometry

Protein–protein binding was examined using an Octet R2 96 system equipped with High Precision Streptavidin biosensors. Measurements were done at RT in Tris buffer (pH 8.0, 100 mM NaCl, 5% glycerol, 0.05% sarkosyl, and 0.5 mg/ml BSA). DprE1 was derivatized with NHS-PEG4-biotin and excess unreacted reagent was removed by desalting. Streptavidin sensors were equilibrated in assay buffer before loading with biotinylated DprE1. Association was then monitored across a DprE2 concentration series of 0.4–6.4 µM, followed by dissociation. A reference sensor lacking immobilized DprE1 was processed in parallel to correct for nonspecific sensor binding. Sensorgrams were analysed using ForteBio Data Analysis software and fitted using a 1:1 interaction model to estimate the apparent equilibrium dissociation constant.

### Analytical ultracentrifugation (AUC)

A Beckman-Coulter XL-A analytical ultracentrifuge with a TiAn50 eight-hole rotor was used for analytical ultracentrifugation (AUC) investigations. Experiments on sedimentation velocity were conducted at 20°C and 40,000 rpm using quartz windows and two-channel epon charcoal centrepieces. Protein samples were examined in the storage buffer at concentrations of 25 μM (1.3 mg/ml DprE1, 0.8 mg/ml DprE2). Data scans were gathered every two minutes, and absorbance measurements were made at a wavelength of 280 nm. The continuous distribution c(s) model in SEDFIT was used to fit the resultant data. The SEDNTERP program was used to determine the solvent’s density and viscosity at 20°C.

### SAXS data acquisition and processing

SAXS measurements were performed using protein samples collected directly from the size-exclusion chromatography (SEC) column in a solution of 25 mM tris, 100 mM NaCl, 5% glycerol, and 0.05% sarkosyl at pH 8.0, without further concentration, as additional concentration resulted in protein aggregation. All small-angle X-ray scattering investigations on protein specimens were performed utilising a proprietary SAXS apparatus (SAXSpace, Anton Paar, Austria). The originating X-rays adhered to a linear collimation curve. Mythen detector (Dectris, Switzerland) was used to capture scattering information. The SAXSDrive program facilitated the management of optical alignment and data gathering. Protein specimens and their associated buffers were subjected to X-ray exposure for three intervals of 60 minutes at 10°C within a singular thermostatically controlled quartz capillary, and the resultant results were averaged. The obtained data were adjusted for beam location utilising SAXSTreat.

Buffer subtraction and desmearing was done using SAXSQuant, as previously documented (32). Desmearing was executed directly on the buffer-subtracted datasets, employing the beam’s line profile in SAXSQuant (33). The resulting datasets depicted profiles gathered from an authentic point source, without any supplementary processing. The acquired SAXS patterns were indicative of the proteins present in the solution. The datasets were documented as the scattering intensity, I(s), graphed versus the momentum transfer vector, s, characterised as 4π(sinθ)/λ (nm⁻¹). The concluding column in the data encompassed the corresponding mistakes in I(s) values.

### SAXS data analysis and quaternary structure modeling

Particle size parameters, such as the radius of gyration (R_g_), were determined using the Guinier approximation applied to the datasets with the built-in plugin of the PRIMUS suite (version 3.0.1) (34). Kratky plots were generated to evaluate the scattering species’ behaviour in solution, distinguishing between globular and Gaussian-chain-like conformations. SAXS-guided rigid-body modelling was performed using SASREFCV. For DprE1, the crystallographic dimer structure was used as the starting model to generate higher-order assemblies comprising three, four, five, or six copies of the dimer. For DprE2, dimeric models obtained from GRAMM docking (clusters 1 and 2) were used to generate assemblies comprising two, four, six, eight, or ten copies of the dimer. For modelling the DprE1–DprE2 complex, the crystallographic DprE1 dimer was combined with the respective DprE2 dimer models from GRAMM clusters 1 and 2. Modelling was performed without imposing point symmetry (P1), using initial translational and rotational search steps of 5 Å and 20°, respectively. Cross-dependency and disconnectivity restraints were applied with penalty weights of 10. Models were evaluated based on their agreement with the experimental SAXS data and the applied structural constraints.

## Supporting Information

This article contains supporting information.

## Acknowledgements

The authors express their gratitude to DST and CSIR-IMTECH for the financial grants (SB/SO/BB/023/2014 and OLP0186, respectively). S.C. acknowledges CSIR for Senior Research Fellowship. The authors acknowledge Dr. Ashish (CSIR-IMTECH) for his assistance with the SAXS experiments and for his valuable guidance. The authors thank Mr. Digvijay Singh Naruka for his assistance with AUC experiments and data analysis. Authors also acknowledge the use of ChatGPT and Claude for language and grammatical corrections at some points.

