## Supporting Information for "Self-association and complex formation of *M. tuberculosis* DprE1 and DprE2 in solution provide new insights for therapeutic intervention"

Raman Parkesh, email: [raman.parkesh@csir.res.in](mailto:raman.parkesh@csir.res.in);

Sonali Chhabra, email: sonaliichhabra@gmail.com

Figure S8. SAXS Fitting of DprE1 and DprE2 SASREF Models………………..…………...9

Figure S9. SAXS Fitting of DprE1-DprE2 Complex SASREF Models…..…………………10

Table S1. Comparison of Molecular Weight as determined by different biophysical techniques ………………………………………………………………………...11

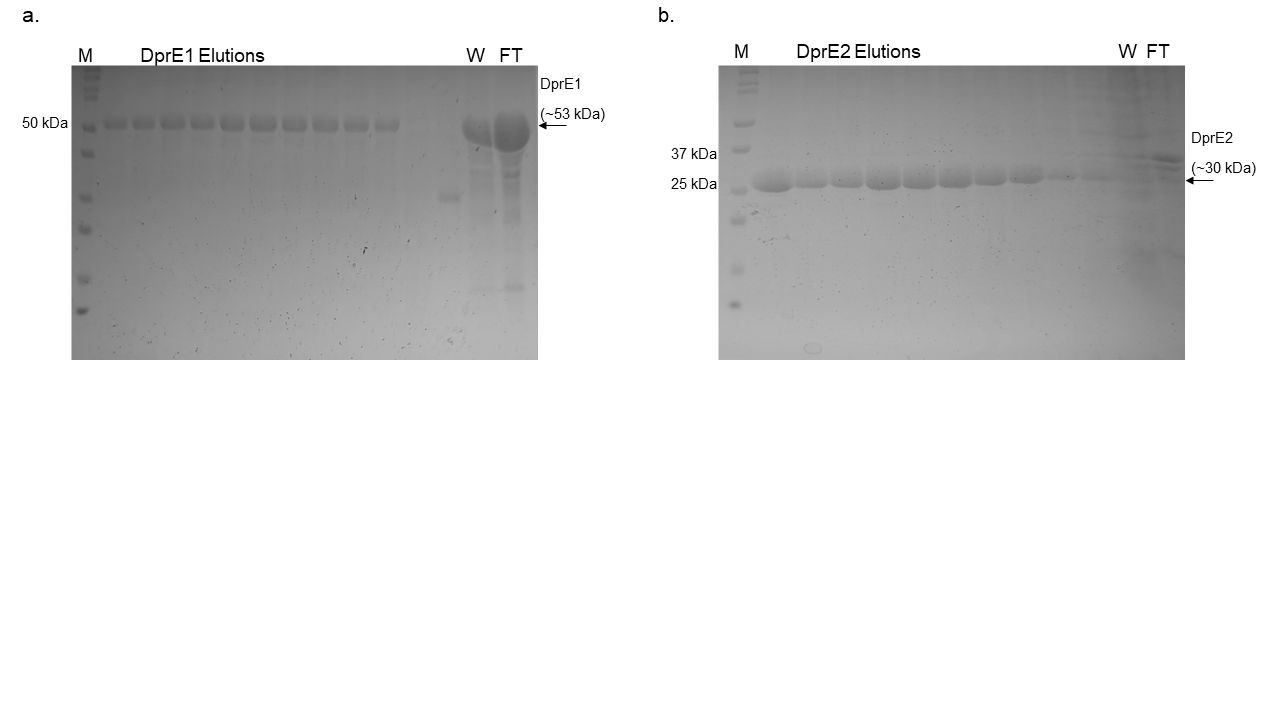

Figure S1. 12% SDS-PAGE gel showing (a) DprE1 (53 kDa) purified by Ni-NTA immobilized metal affinity chromatography (IMAC) and (b) DprE2 purified by Co-NTA IMAC. M, molecular weight marker; W, wash; FT, flow-through.

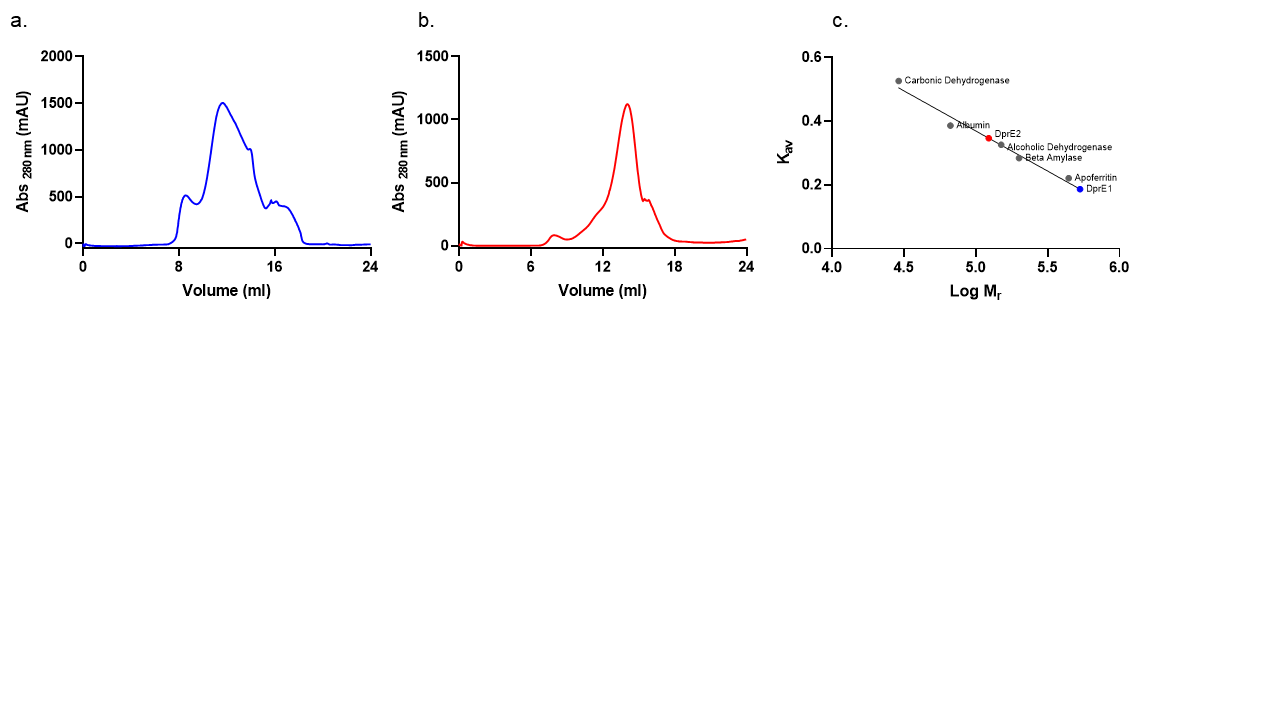

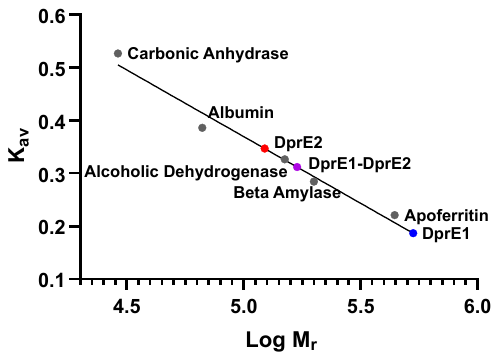

a.	b.	c.

Figure S2. Size-exclusion chromatography profiles of (a) DprE1 and (b) DprE2 on a Superdex 200 10/300 column. (c) Elution profiles of the standard proteins used for K_av_ calculation.

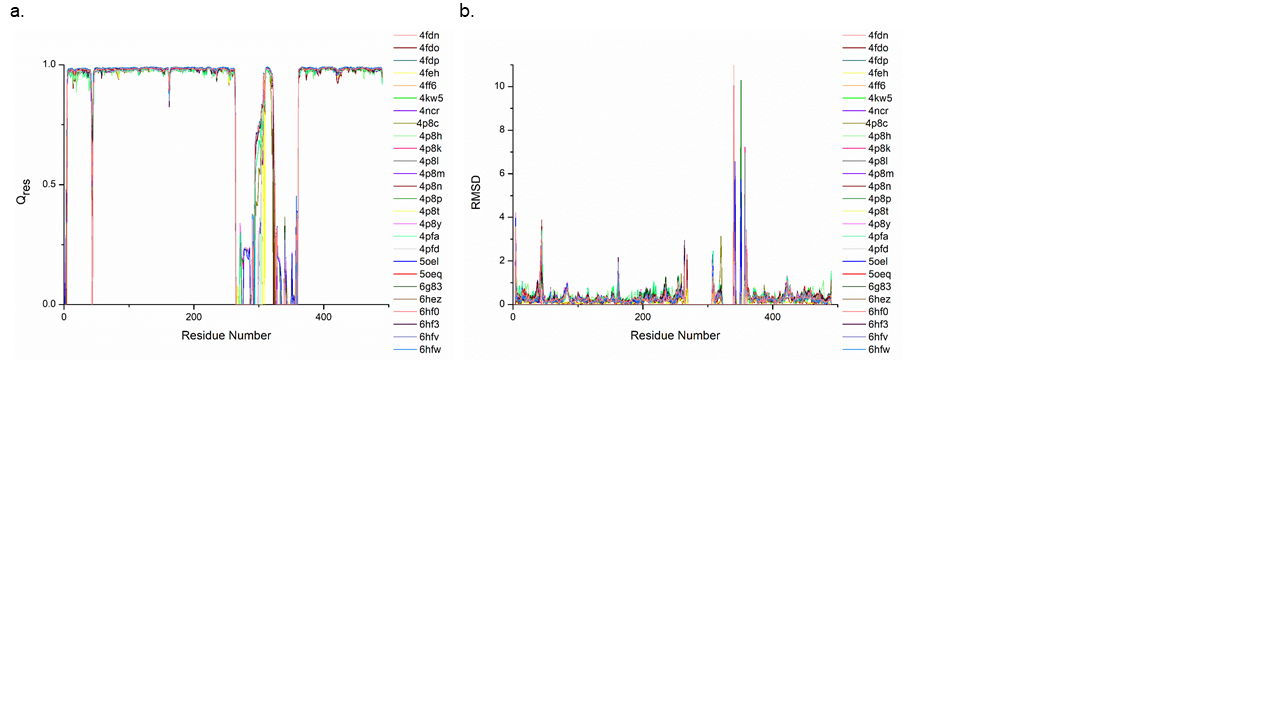

Figure S3. (a) Q_res_ and (b) RMSD plots for 27 crystal structures of Mtb DprE1.

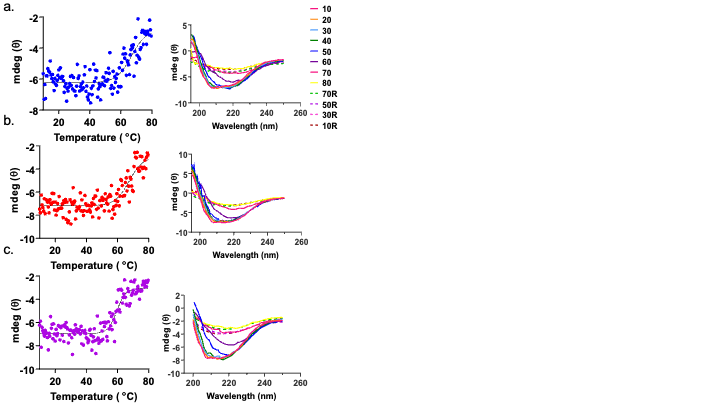

Figure S4. Thermal denaturation monitored by CD at 218 nm between 10 and 80 °C. Melting (solid line) and refolding (dashed line) curves for (a) DprE1, (b) DprE2, and (c) the DprE1–DprE2 complex.

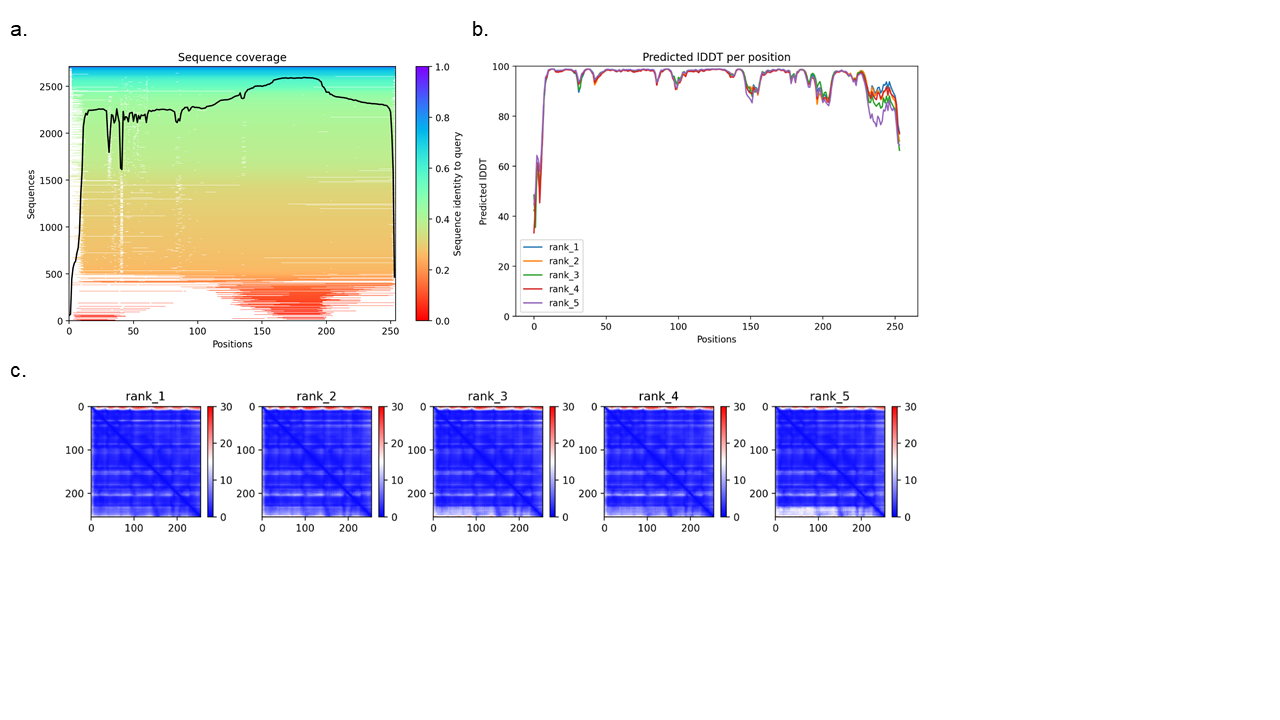

Figure S5. AlphaFold2 server-based structure prediction for the top five ranked models of DprE2. (a) Sequence coverage, showing the number of aligned sequences and their identity to the query sequence. (b) Per-residue predicted local distance difference test (pLDDT) scores. (c) Predicted aligned error (PAE) plots.

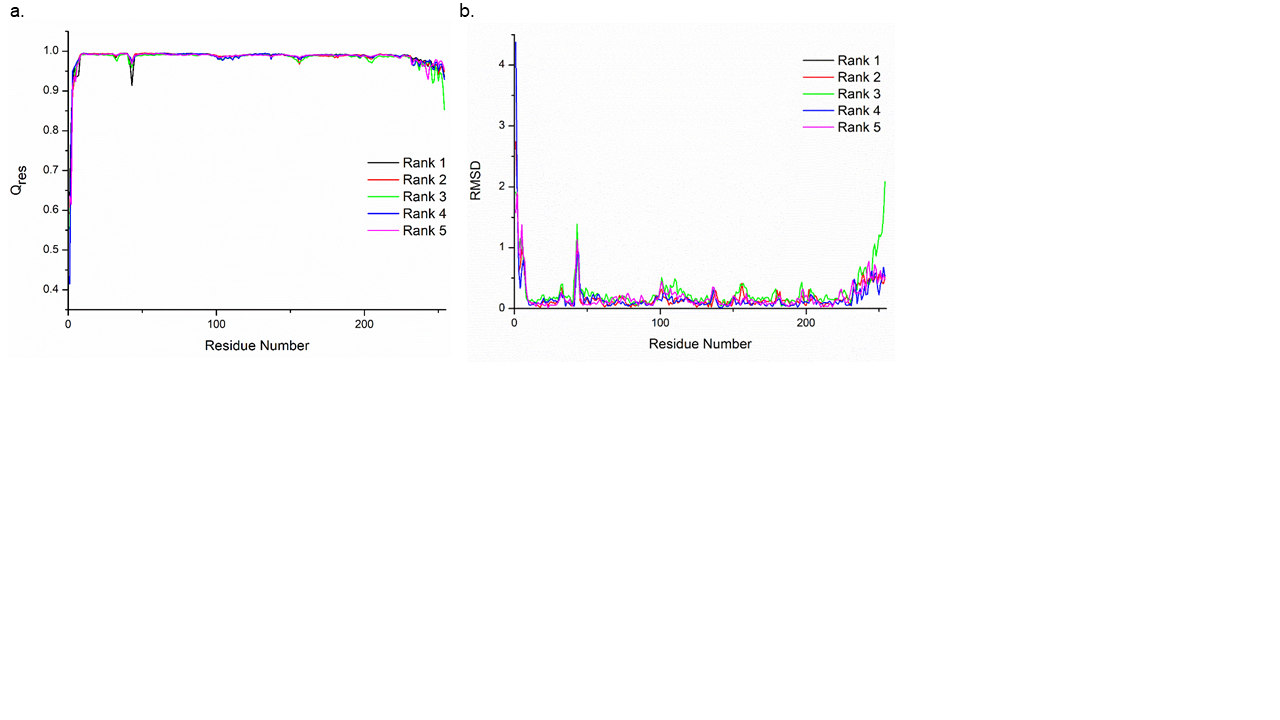

Figure S6. (a) Q_res_ and (b) RMSD plots for the top five ranked AlphaFold2-predicted models of Mtb DprE2.

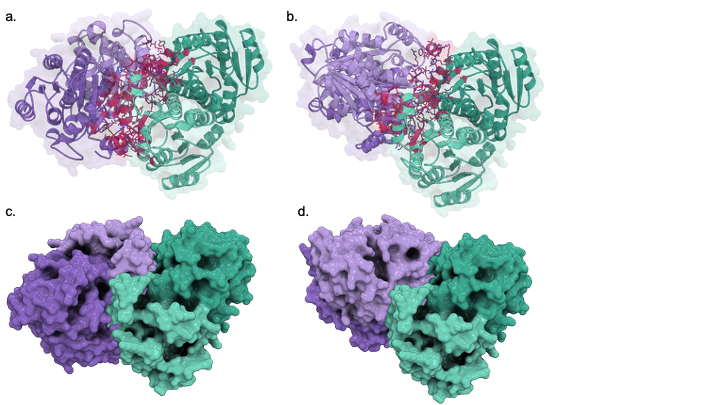

Figure S7. Alternative dimeric arrangements of DprE2 generated using the GRAMM docking server. (a, c) Cluster I and (b, d) Cluster II.

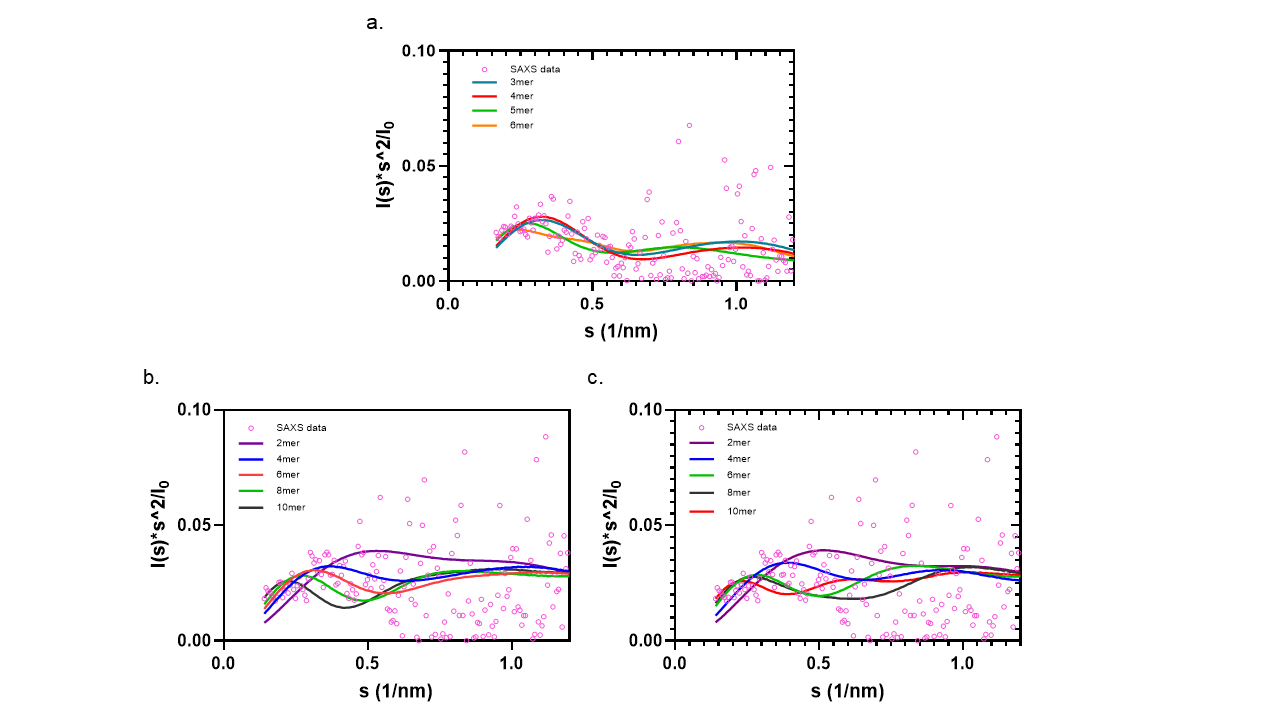

Figure S8. SAXS fitting of structural models of DprE1 and DprE2 using SASREF. Experimental SAXS data are shown as open circles, with the corresponding theoretical scattering profiles obtained from the SASREF models shown as solid lines. a) DprE1, b) DprE2 cluster 1 and c) DprE2 cluster 2

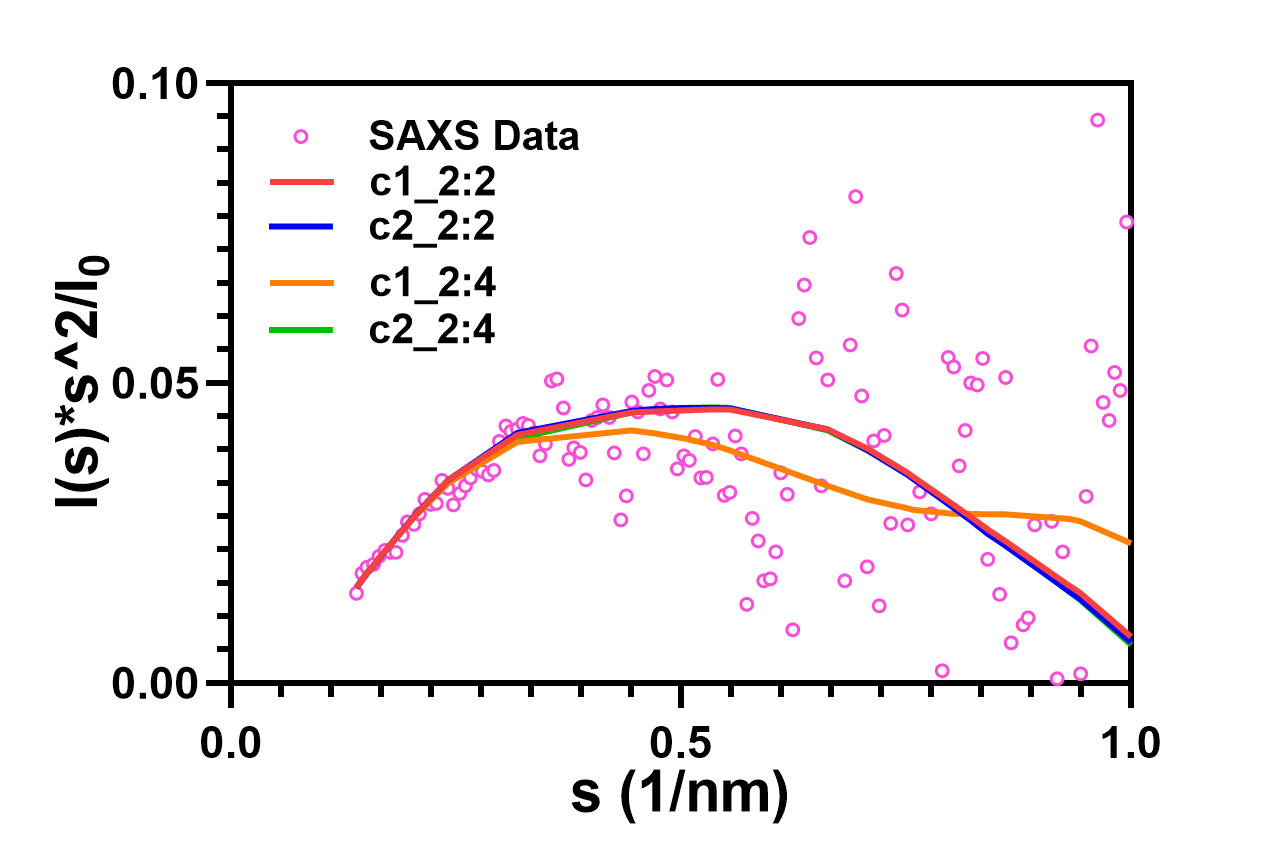

Figure S9. SAXS fitting of alternative structural models of the DprE1–DprE2 complex using SASREF. Experimental SAXS data (magenta open circles) are overlaid with the theoretical scattering profiles calculated for four alternative models: 2:2 stoichiometry using DprE2 docking clusters 1 (red) and 2 (blue), and 2:4 stoichiometry using clusters 1 (orange) and 2 (green). The estimated molecular masses and corresponding χ² values were approximately 160 kDa (χ² = 0.93) for both 2:2 models, and 220 kDa (χ² = 0.97 and 0.91 for clusters 1 and 2, respectively) for the 2:4 models. The plot shows the comparison between the experimental scattering profile and the theoretical profiles obtained from the respective SASREF models.

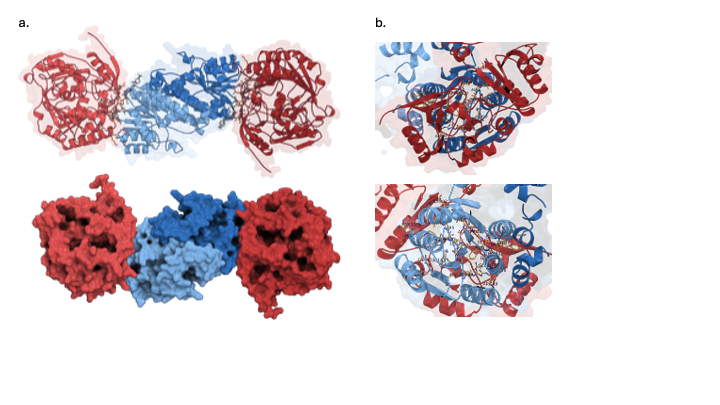

Figure S10. Structural representation of the DprE1-DprE2 protein–protein interaction interface. (a) Ribbon and molecular surface representations of the DprE1–DprE2 complex, with DprE1 and DprE2 colored blue and red, respectively. (b) Enlarged views of the protein–protein interaction interface highlighting the interacting amino acid residues shown as sticks. Structural representations were generated using PyMOL.

Table S1. Comparison of molecular-mass estimates for DprE1, DprE2, and the DprE1-DprE2 complex

| **Protein** | **Monomer MW** | **SASREF model** | **GFC** | **Sedimentation velocity** |
| --- | --- | --- | --- | --- |
| DprE1 | 50 kDa | ~500 kDa | ~50, ~100 and ~500 kDa | ~50, ~100 and ~500 kDa |
| DprE2 | 30 kDa | ~240 kDa | ~120 kDa | ~240 kDa |
| DprE1–DprE2 | 80 kDa (combined) | ~160 kDa (compatible with 2:2) | ~160 kDa | ~160 kDa |
